# Quality control of mitochondria by Renin-b: Priming cardiac metabolism towards resilience

**DOI:** 10.64898/2026.12.07.770718

**Authors:** Kristin Jahn, Heike Wanka, Philipp Lutze, Sabine Ameling, Uwe Völker, Jörg Peters

## Abstract

An alternative transcript of the renin gene, termed Renin-b, protects cardiac cells under ischemia related conditions from death, partly by preserving and modulating mitochondrial functions. Here we aimed to characterize the underlying mechanism of action. We show that Renin-b overexpression in rat H9c2 cardiomyoblasts modulates mitochondrial quality control under normoxic, glucose-replete conditions. Transcriptomic profiling identifies autophagy as the most strongly affected programme, alongside hypoxia- and redox-responsive signaling and repression of mitochondrial biogenesis. Renin-b cells maintain an enlarged autophagosomal pool with reduced p62-dependent cargo turnover, contain less mitochondrial protein, and acquire a stress-inducible mitophagic flux that control cells lack, while respiratory reserve capacity and OXPHOS coupling increase. Lysosomal blockade restores mitochondrial protein and Renin-b protein itself accumulates under the same conditions, identifying the isoform as a substrate of the pathway it engages. Renin-b therefore maintains a smaller but more efficient mitochondrial pool and is itself subject to lysosomal turnover.

## Introduction

Ischemic heart disease followed by acute myocardial infarction (AMI) is one of the most prevalent causes of death wordwide^3,4^. Although early reperfusion prevents extensive loss of myocardial tissue and reduces infarct size, the restoration of blood flow paradoxically triggers ischemia-reperfusion (I/R) injury through oxidative stress and metabolic dysfunction^5–8^. This dual challenge - minimizing ischemic damage while mitigating reperfusion injury - underscores the need for endogenous protective mechanisms that can enhance cellular resilience to oxygen fluctuations^9^. The well-characterized circulating renin-angiotensin system (RAS)augments the progression of cardiac failure after infarction due to the pro-necrotic, pro-apoptotic and pro-inflammatory effects of its effector peptide, angiotensin II^10–12^. Hence, inhibitors of the RAS are valuable drugs in the treatment of cardiac failure. However, recent evidence suggests that a non-classical, intracellular non-secretory renin isoform that does not activate the circulating RAS may be even protective instead of harmful by contributing to cellular stress adaptation in cardiomyocytes^13–16^.

In rats and humans, the renin gene gives rise to more than one transcript through alternative transcriptional initiation^17–19^. The classical secretory exon(1-9) renin or renin-a contains an N-terminal signal peptide directing co-translational targeting to the endoplasmic reticulum^17^ and thus to a secretory pathway. Alternative renin transcripts lacking exon 1 generate cytosolic renin isoforms: (1A-9) renin and [2-9] renin also referred to as Renin-b and renin-c ^17,19,20^. Both variants utilize the first in-frame methionine in exon 2 for translation initiation, resulting in proteins that lack the ER signal peptide^1,16,19^. Consequently, Renin-b is synthesized on free ribosomes and remains intracellular^16,19^. Although a specific mitochondrial targeting signal has not yet been identified, both exon(1A-9) renin and exon(2-9) renin have been reported to be localized to and to be actively imported into mitochondria^1,21^.

Overexpression studies in H9c2 cardiomyoblasts have revealed that Renin-b is associated with pronounced alterations in mitochondrial function and cellular metabolism. At the functional level, Renin-b overexpression during oxygen-glucose depletion (OGD) has been linked to increased respiratory spare capacity; a metabolic shift from oxidative phosphorylation to aerobic glycolysis (Warburg-like phenotype); reduced accumulation of reactive oxygen species (ROS); and markedly improved cell survival^13–15,22^. In apparent contrast to these protective effects, elevated apoptosis rates have also been observed under normoxic conditions, suggesting context-dependent actions of Renin-b^13^. This phenotypic duality -protection under stress versus increased apoptosis under normoxia - raises important questions about the baseline metabolic effects of cytosolic renin and the molecular basis for its context-dependent actions. Most of this work was performed with the (2-9) renin transcript, which contains the coding sequence alone, whereas the (1A-9) renin transcript analysed here additionally carries the 5′ untranslated regions (5′UTR) upstream of exon 2. A difference that leaves the encoded protein unchanged but may affect translation efficiency and the subcellular site of synthesis.

To address this knowledge gap, we systematically characterized the bioenergetic and molecular consequences of Renin-b overexpression in H9c2 cardiomyoblasts under unstressed conditions. Our objectives were to (i) define the bioenergetic and redox phenotype, (ii) map signaling networks, and (iii) explore possible connections between basal normoxic states and pathways implicated in metabolic cardioprotection. To this end, we employed integrated approaches including transcriptomic analysis, extracellular flux analysis, redox profiling and mitochondrial quality assessment to define the baseline phenotype associated with cytosolic renin expression. Our findings provide mechanistic insights into how Renin-b modulates cellular metabolism and signaling networks, potentially priming cardiomyocytes for enhanced stress tolerance through metabolic preconditioning mechanisms.

## Material and Methods

### Cell culture and stable cell lines

H9c2 rat cardiomyoblasts (ATCC, Manassas, VA, USA) were maintained in DMEM containing 25 mM glucose, 10% fetal bovine serum, 100 U/mL penicillin and 100 µg/mL streptomycin, in 75 cm² flasks at 37 °C under 5% CO₂ in a humidified atmosphere. Medium was renewed every three days and cells were passaged at approximately 80% confluence. Stable lines were generated by transfection with the pIRES/Neo vector either empty (pIRES controls) or carrying Ren(1A-9) cDNA. Continuous selection pressure was maintained with 430 µg/mL G418 sulfate. The degree of overexpression was verified by qRT-PCR.

For treatment, seeding densities were adjusted between the two lines to compensate for the slower proliferation of Ren(1A-9) cells, so that comparable cell numbers were reached on the day of treatment. After 3 d of preculture, cells were exposed for 24 h to one of four conditions: control medium, bafilomycin A1 (50 nM), nutrient restriction, or nutrient restriction combined with bafilomycin A1. Nutrient restriction was achieved by diluting complete DMEM 1:10 into DMEM lacking glucose, pyruvate, glutamine and serum, giving final concentrations of 2.5 mM glucose and 1% FCS. Complete nutrient withdrawal, for example in balanced salt solution, was not tolerated by these cells over 24 h.

### Extracellular flux analysis

OCR and ECAR were recorded on a Seahorse XF96 analyser (Agilent, Santa Clara, CA, USA). Cells were seeded at 20 000 per well in 200 µL DMEM and grown overnight. Before measurement the medium was exchanged for 180 µL bicarbonate-free XF base medium adjusted for pH and supplemented with 10 mM glucose, 2 mM sodium pyruvate and 2 mM glutamine, and plates were equilibrated for 1 h at 37 °C without CO₂. Following three baseline cycles, oligomycin (1 µM final) was injected to block ATP synthase, then FCCP (1 µM) to uncouple respiration and determine maximal capacity, and finally rotenone together with antimycin A (0.5 µM each) to define the non-mitochondrial fraction; three measurement cycles were recorded after each injection. Spare respiratory capacity was calculated as the difference between FCCP-stimulated maximal and basal mitochondrial OCR. Coupling efficiency was derived from the oligomycin-sensitive fraction of mitochondrial respiration, and maximal cell respiratory control from the ratio of FCCP-stimulated respiration to oligomycin-insensitive proton leak.

### Normalisation of flux data

Following the Seahorse experiments, the protein concentrations in the wells were quantified in order to minimise variations in cell numbers between the cell lines^22^. To this end, the wells were washed twice with 200 µl PBS before the plates were frozen. After thawing, the cells were lysed in 12 µL RIPA buffer containing 33.3 mmol/L Tris, 3.33 mmol/L EDTA, 100 mmol/L NaCl, 6.67 mmol/L K₂HPO₄, 6.67 % glycerol, 0.67% Triton X-100, 1 mmol/L NaVO₄, 20 mmol/L NaF, 0.1 mmol/L PMSF, 20 mmol/L 2-phosphoglycerate and a protease inhibitor cocktail (Roche Diagnostics). 50 μL of Bradford’s reagent (Roth, Karlsruhe, Germany) was added to 50 μL of the sample diluted in a ration of 1:10 to determine the protein content in accordance with the manufacturer’s instructions (Roth, Karlsruhe, Germany).

### Flow cytometry

Adherent cells were detached with trypsin/EDTA and pooled with floating cells from the supernatant. After centrifugation, pellets were resuspended in culture medium and counted. All measurements were performed on a FACSCalibur (BD Biosciences) with 5 000 gated events per sample; debris was excluded by gating on intact cells and data were processed in CellQuest.

### Mitochondrial membrane potential

1 × 10⁵ cells in 0.5 mL medium were loaded with JC-1 (4 µM, 15 min, 37 °C). Excitation was at 488 nm, emission was collected at 535 nm (monomers) and 595 nm (aggregates); the aggregate-to-monomer ratio was used as a proxy for ΔΨm.

### MitoTracker

1 × 10⁵ cells were incubated with MitoTracker Red CMXRos (100 nM) for 45 min at 37 °C and mean fluorescence intensity (MFI) was recorded.

### Reactive oxygen species

1 × 10⁵ cells in 300 µL medium were loaded with MitoSOX Red (5 µM) for 10 min at 37 °C, washed, resuspended in 200 µl and incubated for another 20 min at 37°C before acquisition. Labelling of 1 × 10⁵ cells with dihydroethidium (DHE, 2 µM) or dihydrorhodamine 123 (DHR, 5 µM) were performed in 300 µl medium for 30 min and 10 min respectively at 37 °C. After washing, cells were resuspended and analysed.

### Cellular ATP content

Cells were seeded at 1 × 10⁴ per well in 96-well plates and grown for 72 h. ATP was quantified with the CellTiter-Glo luminescent assay (Promega) according to the supplier’s protocol, and luminescence was read on a microplate luminometer.

### XTT Assay

Viability of 1×10^5^ cells seeded in 96 well plates was determined by XTT (2,3-bis[2-methyloxy-4-nitro-5-sulfophenyl]-2H-tetrazolium-5-carboxanilide) based in vitro toxicology assay kit (XTT, Sigma Aldrich). After a 24 h growth phase, culture medium was replaced with 100 µl FCS-free HBSS medium per well supplemented with 20 µl of XTT solution. Incubation was carried out for 2 h at 37°C. Cell viability was determined by measuring the absorbance at 450 nm using a microplate spectrophotometer

### Western blot analysis

Cells were lysed in Cell Signaling lysis buffer (#9803) supplemented with protease inhibitors (complete EDTA-free protease inhibitor cocktail (Roche, Rotkreuz, Sitzerland; PMSF), and protein content was determined by BCA assay. 50 µg of protein per lane were separated by SDS-PAGE and transferred to Nitrocellulose membranes. Membranes were probed for LC3B (#3868, cell signaling), p62/SQSTM1 (#5114, cell signaling), TOM20 (ab56783, Abcam) and Renin-b (14291-1-AP, Proteintech). Signals were visualised by enhanced chemiluminescence on a ChemiDoc-MP Imaging System (Bio-Rad). β-actin was recorded as a qualitative loading control.

Band intensities were quantified as adjusted volumes (Image Lab version 6.1), normalised to β-actin of the same lane and expressed relative to the pIRES control lane of the same blot. Mitophagic flux was calculated as the ratio of TOM20 with and without bafilomycin A1 within each cell line and condition. All values were log2-transformed prior to statistical analysis.

### Transcriptomics

Total RNA was isolated from the cells using peqGOLD TriFast™ in accordance with the manufacturer’s protocol. The RNA samples were purified using the RNA Clean-Up and Concentration Micro Kit. The RNA concentration was determined spectrophotometrically (NanoDrop 8000) and quality control was carried out using an Agilent 2100 Bioanalyzer.

Microarray analysis was performed using individual RNA samples (n = 3 for pIRES and n=4 for Ren(1A-9), which were prepared in accordance with the manufacturer’s instructions for the GeneChip™ WT PLUS Reagent Kit (Thermo Fisher Scientific, City, US state abbreviation, Country) and hybridised onto GeneChip™ RTA-1_0 Rat Arrays (Thermo Fisher Scientific). Quality control of the hybridisations and data analysis were carried out using the Transcriptome Analysis Console (Thermo Fisher Scientific). The data were normalised using the Robust Multi-chip Analysis algorithm.

To identify genes with significantly different expression levels (q-value < 0.05, fold change ≥ 1.3-fold), a one-way analysis of variance (ANOVA) (using Bayesian estimation) was performed, with p-values corrected for multiple comparisons using the Benjamini–Hochberg correction. The significantly differentially expressed genes were subsequently subjected to an in silico pathway analysis using the Ingenuity Pathway Analysis software (Ingenuity Systems, Inc., Redwood City, CA, USA). This enrichment analysis was based on all rat genes annotated in the database.

### Quantitative RT-PCR

Total RNA was isolated with a column-based kit and assessed spectrophotometrically. Reverse transcription used a high-capacity cDNA kit, and cDNA was stored at −70 °C. Reactions contained 20 ng cDNA in duplicate together with a SYBR green master mix and transcript-specific primers. Renin transcripts were amplified with the following pairs: exon(1-9) fwd ATGAATTCACCCCATTCAGC / rev CCAGATGGGCGGGAGGAGGATG; exon(1A-9) fwd TGAATTTCCCCAGTCAGTGAT / rev GAATTCACCCCATTCAGCAC; exon(2-9) fwd GCTCCTGGCAGATCACCAT / rev CCTGGCTACAGTTCACAACGTA. YWHAZ served as reference gene (fwd CATCTGCAACGACGTACTGTCTCT / rev GACTGGTCCACAATTCCTTTCTTG) and quantification followed the 2^−ΔCT^ method.

### Statistics

Data are given as mean ± SEM of independently performed experiments. One-way or two-way ANOVA with Sidak post hoc testing was applied as appropriate, or ANOVA on ranks (Kruskal-Wallis) where variances were unequal. Analyses were carried out in GraphPad Prism. p < 0.05 was considered significant.

## Results

### Renin-b alters cellular energy metabolism under basal conditions

To assess the impact of cytosolic renin on basal energy metabolism, H9c2 cardiomyoblasts overexpressing the full-length Ren(1A-9) transcript were compared to untransfected H9c2 cells and transfection control (pIRES) under normoxic, glucose-replete conditions. Initial measurements of the cells energy status showed an equal intracellular ATP content among groups, whereas the activity of NAD(P)H-dependent dehydrogenase was increased upon Ren(1A-9) overexpression (**Figure 1** A, B). For a detailed insight into cellular bioenergetics and energy generation extracellular flux analysis (seahorse) was applied. Measurement of the oxygen consumption rate (OCR) was done first under unstressed conditions, then followed by sequential injection of oligomycin (complex V inhibitor, blocking oxygen driven ATP production), FCCP (mitochondrial uncoupler, uncoupling proton gradient across the mitochondrial membrane) and Rotenon/Antimycin A (complex I and III inhibitor, completely blocking OXPHOS). In parallel to OCR measurements, extracellular acidification rate (ECAR) was recorded to assess glycolytic activity (**Figure 1** C, D). Basal OCR differed between groups with a moderate increase in Ren(1A-9) overexpressing cells, which subsequent analysis revealed to be primarily due to non-mitochondrial oxygen consumption (Figure 2 C).

**Figure 1:**
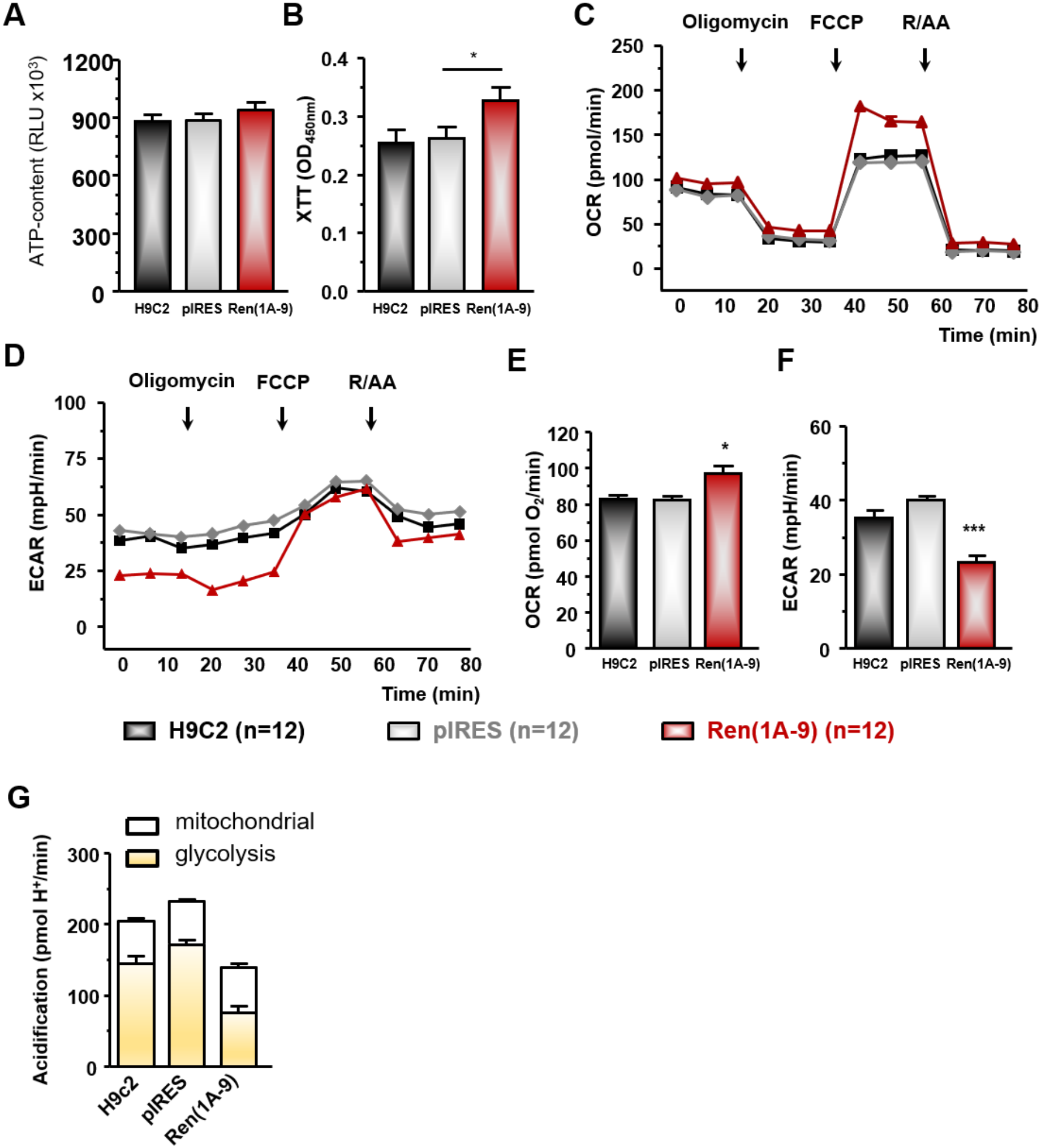
Renin-b overexpression alters cellular energy metabolism under basal conditions. H9c2 cardiomyoblasts overexpressing Ren(1A-9) were compared to untransfected control and transfection control (pIRES) under normoxic, glucose-replete conditions. (A) Intracellular ATP content measured by luminescence-based CellTiter-Glo assay. (B) NAD(P)H-dependent dehydrogenase activity determined by XTT assay. (C) Oxygen consumption rate (OCR) measured by Seahorse extracellular flux analyzer. Sequential injections: oligomycin (Complex V inhibitor), FCCP (mitochondrial uncoupler), rotenone/antimycin A (Complex I/III inhibitors). Data points represent 3-minute intervals. (D) Extracellular acidification rate (ECAR) from the same experiment. (E, F) Quantification of basal OCR and ECAR values. (G) Relative contribution of mitochondrial respiration vs. glycolysis to total proton production. Data represent mean ± SEM from n=12 independent experiments; *p ≤ 0.05, **p ≤ 0.01, ***p ≤ 0.001.

**Figure 2:**
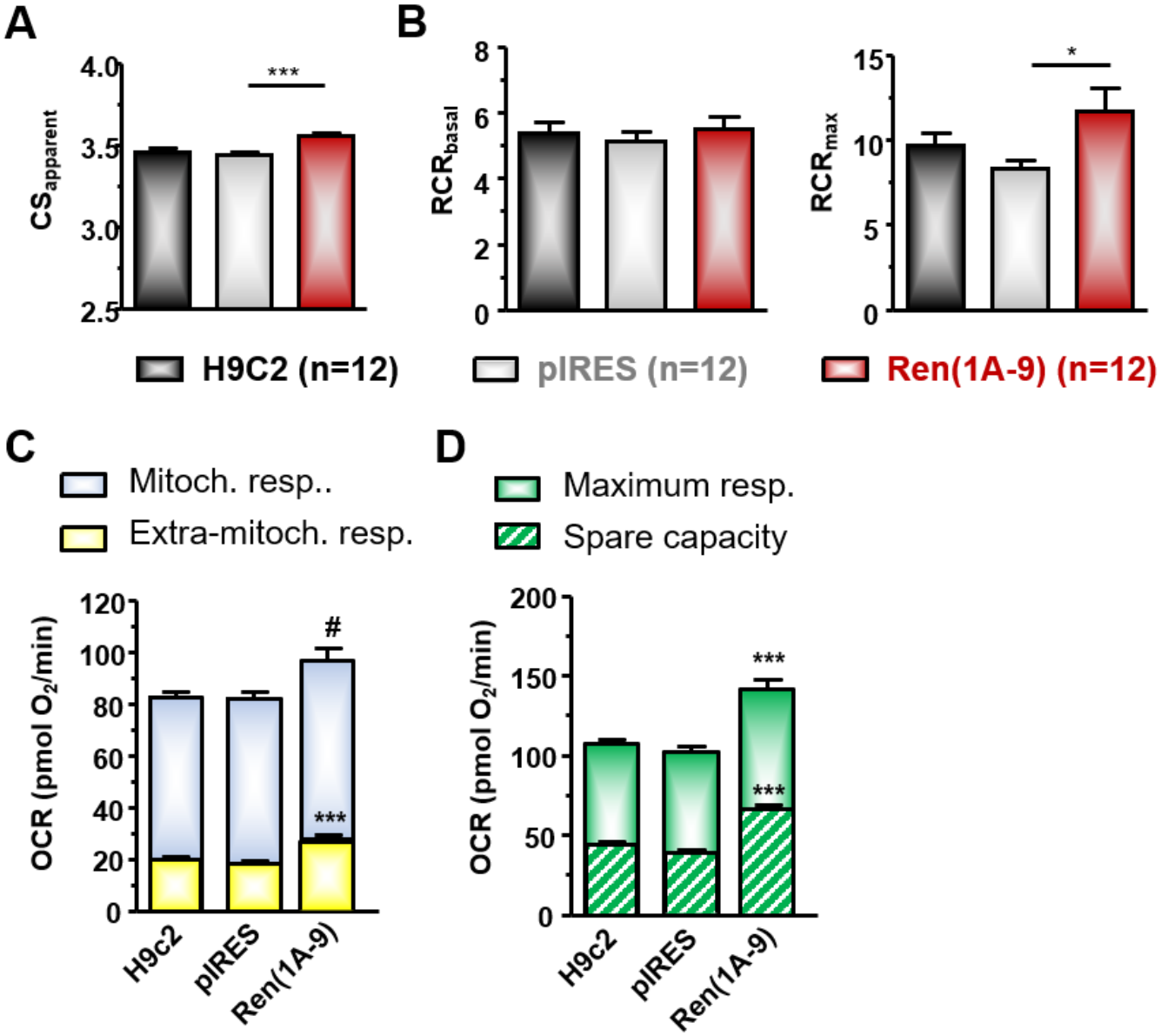
Enhanced oxidative phosphorylation efficiency and respiratory reserve in Ren(1A-9) cells. Parameters derived from Seahorse analysis of OCR traces. (A) Coupling state as a measure for ATP-linked respiration. (B) Respiratory control ratio (RCR) calculated as ATP-linked divided by proton leak respiration under basal (left) and stress-induced (FCCP, right) conditions. (C) OCR divided into the mitochondrial respiration component (blue) in contrast to the non-mitochondrial respiration component (yellow). (D) OCR values representing maximal respiration after FCCP injection, with spare respiratory capacity determined as the difference between maximal and basal OCR. Data represent mean ± SEM from n=12 independent experiments; *p ≤ 0.05, **p ≤ 0.01, ***p ≤ 0.001.

Consistent with unchanged ATP levels, OCR following oligomycin injection was comparable between Ren(1A-9) and control cells. Upon FCCP-induced mitochondrial uncoupling, Ren(1A-9) cells exhibited a significant increase in OCR compared to controls (**Figure 1** C, E). Basal (ECAR) was significantly reduced in Ren(1A-9) cells, whereas FCCP stimulation increased ECAR even up to control levels (**Figure 1** D, F). Illustration of the relative contributions of mitochondrial respiration and glycolysis to total extracellular acidification, reveals a lower glycolytic fraction and reduced net proton release in Ren(1A-9) cells (**Figure 1** G).

Enhanced oxidative phosphorylation efficiency and mitochondrial respiratory capacity For a more precise quantification of mitochondrial respiration, specific respiratory parameters were extracted from Seahorse OCR profiles. Coupling state, which represents ATP-linked respiration was significantly higher in Ren(1A-9) cells compared to both control cell lines (Figure 2 A). A further measure for OXPHOS efficiency is the respiratory control ratio (RCR), calculated as ATP-linked respiration divided by proton leak respiration (RCRbasal) and as FCCP-stimulated respiration divided by proton leak respiration (RCRmax). RCR in Ren(1A-9) cells was unaltered at baseline but elevated by about 37% under FCCP stimulation (Figure 2 B). Notably, the slight increase in basal OCR in Ren(1A-9) cells was attributable to non-mitochondrial oxygen consumption rather than OXPHOS-linked respiration (Figure 2 C). Following FCCP addition, which dissipates the mitochondrial proton gradient and drives the electron transport chain at its maximal capacity, all three groups exhibited an increase in OCR (**Figure 1** C). Compared to controls Ren(1A-9) cells displayed a significantly elevated maximal respiration, exceeding the control value by about 38 % and a significantly increased spare respiratory capacity (defined as the difference between maximal and basal mitochondrial OCR), which was higher by about 63 % (Figure 2 D).

### Renin-b expression increases ROS levels while maintaining mitochondrial integrity

To investigate the basis for altered metabolic parameters, we assessed mitochondrial integrity and cellular redox status. Flow cytometric analysis revealed increased MitoTracker fluorescence in Ren(1A-9) cells (Figure 3 A), consistent with either an increased mitochondrial membrane potential or increased oxidation of the probe. However, mitochondrial membrane potential (ΔΨm) measured by JC-1 red/green fluorescence ratio was unchanged across groups (Figure 3 B). Therefore, inner mitochondrial membrane depolarization did not account for the increased Mitotracker levels in Ren(1A-9) cells. ROS levels were assessed using compartment specific fluorescent probes: MitoSOX to detect mitochondria generated superoxide, dihydroethidium (DHE) to measure cytosolic superoxide levels, and dihydrorhodamine 123 (DHR) to quantify overall cellular ROS. Superoxide levels were selectively elevated in Ren(1A-9) mitochondria but not in the cytosol (Figure 3 C, D). Total cellular ROS levels were consistently higher in the Ren(1A-9) group.

**Figure 3:**
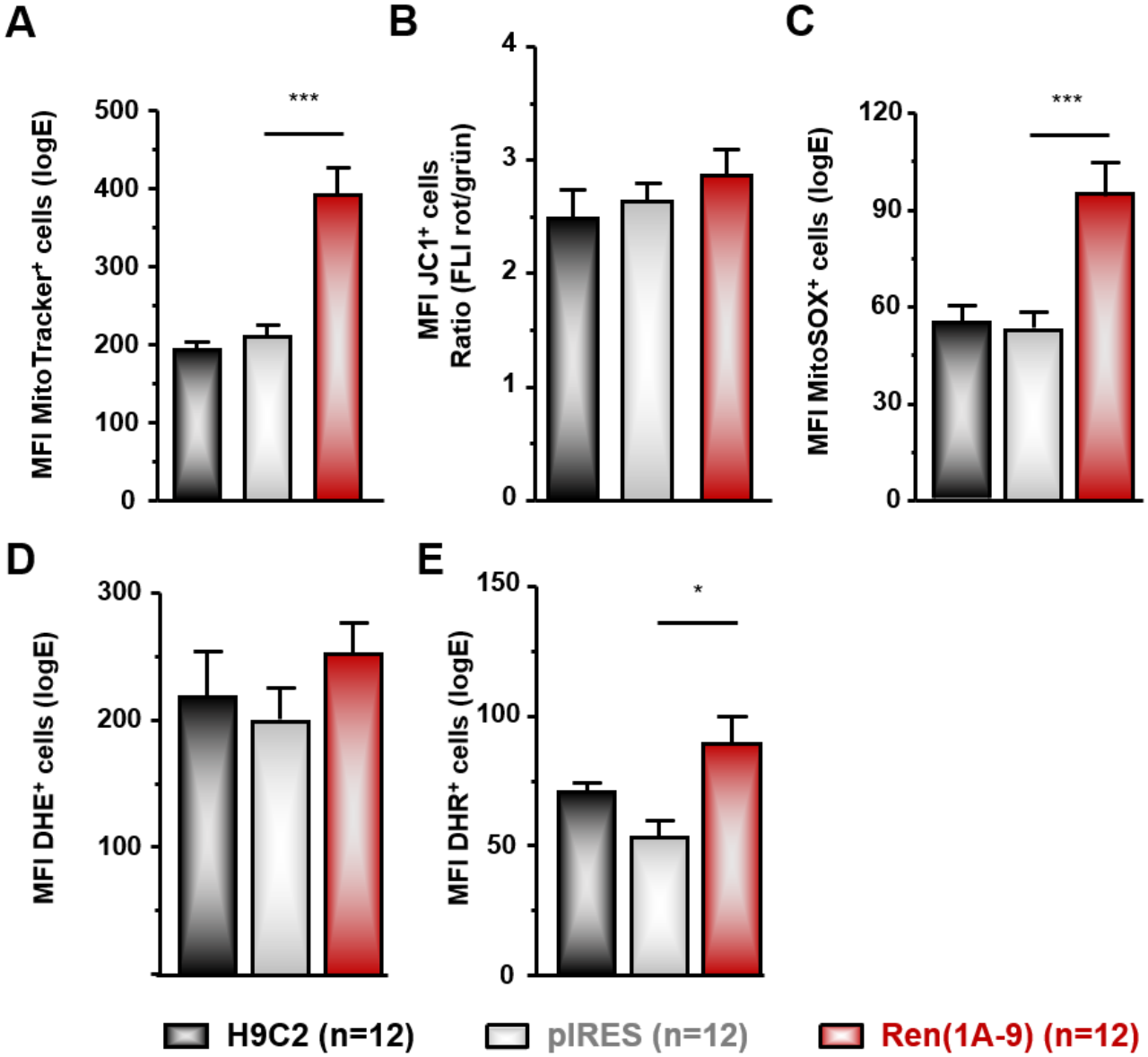
Increased ROS generation with preserved mitochondrial integrity in Ren(1A-9) cells. Analysis of mitochondrial integrity and ROS production by flowcytometry using specific fluorescent probes. (A) Mean fluorescence intensity of MitoTracker positive cells. (B) Mitochondrial membrane potential (ΔΨm) measured by the JC-1 red/green fluorescence ratio. (C) Mitochondrial superoxide levels quantified by mean fluorescence intensity of MitoSOX positive cells. (D) Cytoplasmic superoxide measured by mean fluorescence intensity of dihydroethidium (DHE)positive cells. (E) Total cellular ROS quantified by measurement of mean fluorescence intensity of dihydrorhodamine 123 (DHR) fluorescence positive cells. Data represent mean ± SEM from n=12 independent experiments; *p ≤ 0.05, **p ≤ 0.01, ***p ≤ 0.001.

Transcriptomic analysis reveals stress-associated metabolic reprogramming Transcriptomics revealed significant pathway changes in Ren(1A-9) overexpressing cells (**Figure 4** A). IPA pathway analysis identified autophagy as the most strongly enriched pathway, with a clear predominance of upregulated genes (19 of 30 up). Similar activation was observed for HIF signaling (19 of 27 up), and NRF2-mediated oxidative stress response (19 of 29 up). Hypoxia signaling involved 12 genes with a nearly balanced distribution (7 up, 5 down). Metabolic pathways showed divergent regulation: the TCA cycle genes were evenly affected, oxidative phosphorylation genes were predominantly downregulated (4 of 5), while glycolytic genes were predominantly upregulated (5 of 6); mitochondrial dysfunction (15 genes) and the mitochondrial L-carnitine shuttle (2 genes, both downregulated) were likewise represented (**Figure 4** A).

**Figure 4:**
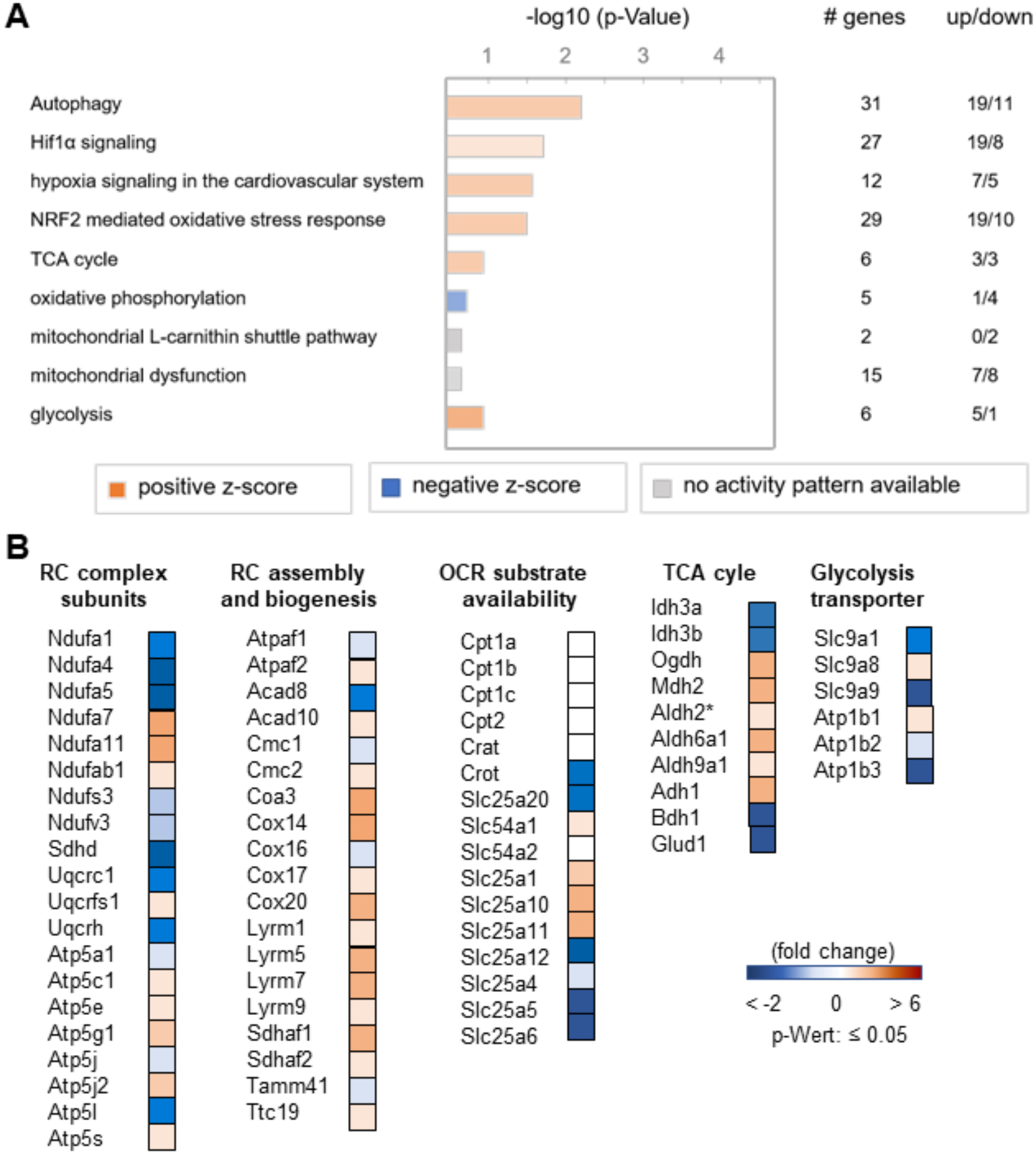
Transcriptomic reprogramming towards hypoxia-adaptive and ROS-responsive pathways. RNA-sequencing analysis of Ren(1A-9) versus pIRES control cells. (A) IPA pathway analysis highlighting differentially regulated pathways in Ren(1a-9) cells. In addition, the overall count of genes with altered regulation and their distribution into up- and down regulated are presented (B) Heatmap of selected differentially expressed genes related to oxidative phosphorylation, glycolysis and TCA cycle. Number of replicates for each condition n=3-4. Color scheme adjusted p ≤ 0.05.

Individual gene expression analysis (Figure 4 B) revealed distinct alterations across respiratory chain (RC) complexes, assembly factors and transporters. Among RC subunits, the majority of complex I transcripts (Ndufa1, Ndufa4, Ndufa5, Ndufs3, Ndufv3) were downregulated, as were Sdhd (complex II) and Uqcrc1 and Uqcrh (complex III), although individual complex I genes (Ndufa7, Ndufa11) were upregulated. Complex V subunits showed no uniform direction, with five transcripts upregulated and three downregulated. In contrast, assembly factors and chaperones specific for complexes II (Sdhaf1), III (Lyrm7) and IV (Coa3, Cox14) were consistently upregulated. Among mitochondrial carriers, the citrate (Slc25a1), dicarboxylate (Slc25a10) and oxoglutarate (Slc25a11) carriers were upregulated, whereas the aspartate-glutamate carrier Slc25a12, the carnitine-acylcarnitine translocase Slc25a20 and all three adenine nucleotide translocases (Slc25a4, Slc25a5, Slc25a6) were downregulated. TCA cycle enzyme genes showed mixed regulation, while Na+/H+ exchangers (Slc9a1, Slc9a9) and the Na+/K+-ATPase beta subunit Atp1b3 were downregulated (**Figure 4** B).

Renin-b represses mitochondrial biogenesis and induces receptor-mediated mitophagy transcripts

Analysis of mitochondrial quality control genes revealed a coordinated repression of the biogenesis axis, with Pparg1b (PGC-1beta) and Tfam among the most strongly downregulated transcripts, whereas the fusion genes Mfn1 and Mfn2 were unchanged. In contrast, mitophagy receptors and adaptors (Bnip3, Sqstm1/p62, Optn, Nbr1), the fission factors Fis1 and Mtfr1, and components of the autophagy-lysosome programme (Ulk1, Atg9a, Rab7b, Mitf) were upregulated. Notably, the canonical ubiquitin-dependent PINK1/Parkin branch was unchanged.

### Renin-b expands the autophagosomal pool and confers stress-inducible mitochondrial turnover

To test whether the transcriptional autophagy signature translates into altered pathway activity, we assessed autophagy markers by Western blot after 24 h of treatment with bafilomycin A1 (50 nM), nutrient restriction, or both (Figure 5 B). Basal LC3B was significantly higher in Ren(1A-9) cells than in pIRES controls, in which the signal was close to the detection limit. The same difference was present under nutrient restriction (Figure 5 C).

**Figure 5:**
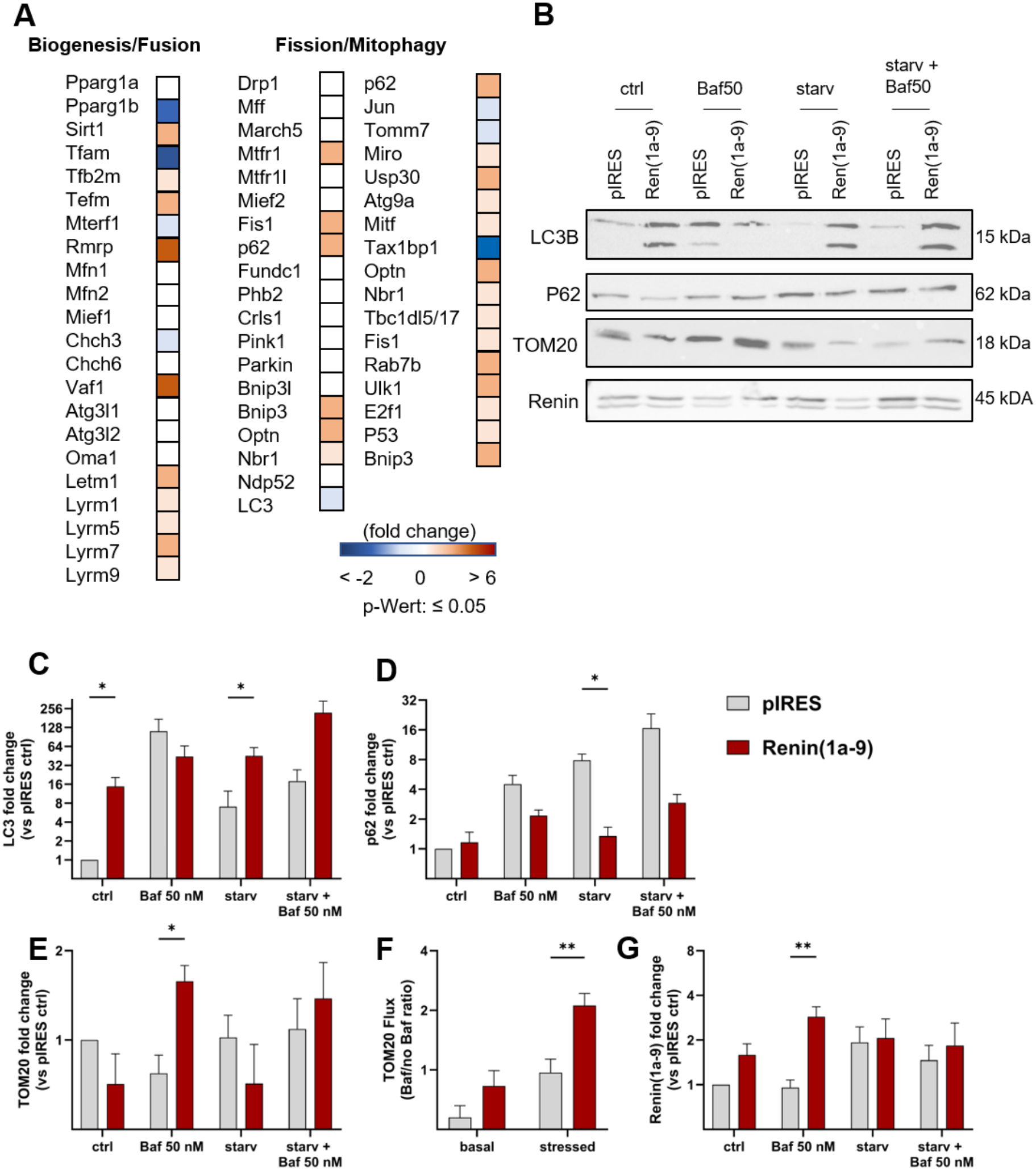
Mitochondrial quality control in Ren(1A-9) cells at the transcript and protein level. (A) Differential expression of biogenesis related genes (left)mitophagy-related genes (right). Color scheme adjusted p ≤ 0.05. (B) Representative Western blots of LC3B, p62/SQSTM1, TOM20 and Renin-b in pIRES and Ren(1A-9) cells. Cells were exposed for 24 h to control medium, bafilomycin A1 (50 nM), nutrient restriction (starv) or the combination of both. Molecular weights are indicated on the right. (C–G) Densitometric quantification of the blots shown in (B). All signals were normalised to β-actin of the same lane and are expressed relative to the pIRES control lane of the same blot. (C) LC3B. (D) p62/SQSTM1. (E) TOM20. (F) Mitophagic flux, calculated within each cell line as the ratio of TOM20 with and without bafilomycin A1, under basal conditions and under nutrient restriction (stressed). (G) Renin-b. Data represent mean ± SEM from n=4 independent experiments; *p ≤ 0.05, **p ≤ 0.01

Bafilomycin A1 raised the LC3B signal in both lines compared to untreated controls, confirming that the lysosomal step was intact. The highest LC3B values were reached in Ren(1A-9) cells under combined nutrient restriction and bafilomycin A1. The autophagy receptor p62/SQSTM1 responded in the opposite direction. Under basal conditions it did not differ between the two lines. Nutrient restriction led to a pronounced accumulation of p62 in pIRES controls that was significantly smaller in Ren(1A-9) cells, with the same tendency under bafilomycin A1 and under the combined treatment (Figure 5 D).

We next examined the outer mitochondrial membrane protein TOM20 as a marker of mitochondrial content. Under basal conditions TOM20 tended to be lower in Ren(1A-9) cells, although this difference did not reach significance (Figure 5 E). Bafilomycin A1 raised TOM20 in Ren(1A-9) cells to levels significantly above those of pIRES controls, while leaving control cells unchanged. Mitophagic flux was then calculated within each line as the ratio of TOM20 with and without bafilomycin A1. Under basal conditions neither line showed a substantial net flux. Under nutrient restriction, flux remained unchanged in pIRES controls and more than doubled in Ren(1A-9) cells (Figure 5 F).

Finally, we asked why Renin-b protein has remained difficult to detect despite robust transcript overexpression. Quantitative RT-PCR confirmed a four-fold excess of Renin-b transcript levels in Ren(1A-9) cells (suppl. Fig. 1). However, at the protein level the mean under basal conditions amounted to only about 1.7-fold (Figure 5 G). Lysosomal blockade changed this picture. Renin-b accumulated in Ren(1A-9) cells while remaining unchanged in pIRES controls, bringing the ratio between the lines to approximately 3.3 and thus close to the value seen at the transcript level. In pIRES controls, nutrient restriction alone raised the Renin-b signal as expected.

## Discussion

Overexpression of the full length transcript of cytosolic renin (Renin-b) in H9c2 cardiomyoblasts led to an altered metabolic phenotype characterized by: i) enhanced spare respiratory capacity and OXPHOS coupling efficiency, ii) preserved ATP production despite reduced ECAR, iii) increased ROS levels without impaired ΔΨm and iv) transcriptional activation of the HIF-1α and NRF2 pathways together with upregulation of mitophagy-related genes and repression of the PGC-1beta/TFAM biogenesis axis, v) an expanded autophagosomal pool that remains fully inducible and is accompanied by reduced p62-dependent cargo turnover, vi) a stress-inducible mitophagic flux that is absent in control cells, and vii) lysosomal degradation of Renin-b itself.

Our findings complement and extend the established role of Renin-b as a stress-inducible cardioprotective factor in rat cardiomyoblasts. Previous studies have demonstrated that Renin-b overexpression confers protection against ischemic injury, while Renin-b knock down increased vulnerability^22^. Protective effects comprise improved survival with lower necrosis and apoptosis rates, limited oxidative stress and a reduction of infarct size in isolated perfused hearts of transgenic rats subjected to ischemia and reperfusion^13,14,23^. Importantly, these protective effects are observed not only in overexpression studies but also correlate with endogenous Renin-b upregulation occurring in response to ischemic conditions^18,24^. Comparable transcriptional and bioenergetic changes have been reported for the (2-9) Renin transcript^15,22^. But whether 5’ UTR present in the transcript used here alters the amount, timing or subcellular site of renin-b synthesis remains an open question. However, earlier investigations focused on Renin-b in stress contexts, while the baseline phenotype of sustained expression remained poorly characterized and were not grounded on the expression of the full-length alternative transcript as it occurs in vivo in the rat. Our data not only confirm previous results with a truncated transcript but extend this established function with a fundamentally new concept: Renin-b can preventively prepare cells for future stress even under basal conditions.

Our transcriptome and functional data are consistent with a coordinated hypoxia–redox program. The HIF-1α pathway, although seemingly counterintuitive, can be activated through non-hypoxic mechanisms via succinate or fumarate accumulation^25,26^. It shifts metabolism towards glycolysis while limiting pyruvate entry into the TCA cycle, thereby suppressing OxPhos^27^. Additionally, HIF-1α has also been shown to repress the expression of genes encoding ETC components further reducing the cell’s OxPhos capacity^28^. In parallel, the Nrf2 (nuclear factor erythroid 2–related factor 2) signaling pathway is transcriptionally activated. Nrf2 is a master regulator of the classical antioxidant defenses system and plays a crucial role in maintaining mitochondrial function under oxidative stress^29^. Activation of Nrf2 also promotes mitochondrial quality control by supporting mitochondrial dynamics (fusion/fission) and mitophagy^29,30^. This is reflected in the upregulation of mitophagy receptors and fission genes, particularly Bnip3 and Fis1, and is supported at the protein level by the expanded autophagosomal pool and the bafilomycin-sensitive turnover of TOM20.

The functional data further specify which branch of mitophagy is engaged. BNIP3 recruits autophagosomes through direct LIR-mediated binding to LC3 and does not require ubiquitination or p62, whereas the PINK1/Parkin route depends on both. The markedly smaller p62 accumulation in Renin-b expressing cells upon lysosomal blockade converges with the transcriptional silence of Pink1, Prkn, Bnip3l/Nix and Fundc1. Together these observations place the activity in these cells in the receptor-mediated branch of mitophagy, which is driven by direct LIR-dependent binding of BNIP3 to LC3 and proceeds largely independently of p62^31–34^. Because BNIP3 is itself a HIF-1α target gene, this places mitochondrial quality control downstream of the same hypoxia-responsive programme that shapes the metabolic phenotype^35^. The elevated mitochondrial ROS levels we observed occur without mitochondrial membrane potential depolarization or ATP depletion, which is consistent with a signaling function rather than oxidative damage^36^. These reactive species can stabilize HIF-1α, activate Nrf2, and stimulate mitophagy, thereby integrating redox signals with mitochondrial quality control mechanisms^29,36,37^. The combination of elevated but non-toxic ROS levels, preserved mitochondrial function, and enhanced mitophagy gene expression is consistent with mitohormetic signaling, a process where mild oxidative stress pre-activates cellular protective mechanisms, preparing cells for subsequent stress challenges^38^.

On the functional level, the most prominent feature of Renin-b expressing cells is their highly elevated spare respiratory capacity (SRC) which is widely recognized as a predictor of stress tolerance. The elevated SRC seems paradoxical due to the transcriptional downregulation of multiple ETC subunits. Nevertheless, this finding, along with the increased OxPhos coupling efficiency, further supports the concept of a Renin-b driven improvement in quality and efficiency of the existing mitochondrial pool. Pathways with established links to an increased SRC include the PI3K/Akt pathway, with downstream activation of Nrf2 and BNIP3^15,39–41^. Nrf2 target genes and Bnip3 are transcriptionally upregulated in the present dataset. PI3K/Akt activation by Renin-b has been reported previously in the same model but was not assessed here^15^.

The functional autophagy data reveal a pattern that mirrors the respiratory phenotype. Under basal conditions, neither cell line displayed a substantial net mitophagic flux, and the reduced TOM20 content of Renin-b expressing cells was not accompanied by significant turnover at rest. But under nutrient restriction the two lines significantly differed, with mitophagic flux more than doubling in Renin-b cells while remaining unchanged in controls. The relevant difference therefore lies not in the basal rate but in the reserve that can be mobilised on demand, precisely the logic underlying spare respiratory capacity, which is likewise defined by the distance between resting and maximal performance rather than by resting activity itself. Mitochondrial respiration and mitochondrial quality control therefore showed the same feature. In both, Renin-b expressing cells hold capacity in reserve that control cells cannot recruit. The enlarged basal autophagosomal pool may be what provides this reserve, with degradative machinery already in place when stress arrives. That the pool can still be expanded by combined nutrient restriction and lysosomal blockade shows that it is not saturated and that this capacity remains available.

In conclusion, this pattern suggests that Renin-b overexpression drives continuous mitochondrial quality control, producing a smaller but more efficient and stress-adapted mitochondrial network. The reduced TOM20 content, its rescue by lysosomal blockade and the transcriptional repression of the PGC-1beta/TFAM axis together indicate that accelerated removal and reduced replacement both contribute to this downsizing. This kind of remodeling would allow cells to rapidly meet energy demands during stress while maintaining the metabolic flexibility characteristic of a preconditioned state. Nevertheless, direct evidence that these changes causally mediate stress protection requires future loss-of-function studies and stress-challenge experiments.

Renin-b protein has never been reliably detectable by Western blot, even in overexpressing cells. Under lysosomal blockade, however, the protein ratio between overexpressing and control cells for the first time approached the four-fold difference seen at the transcript level. Renin-b localises to mitochondria, and its overexpression accelerates their degradation. The protein is therefore removed along with them. This constitutes a self-limiting loop at the protein level, in which higher expression leads to faster degradation. A candidate link between renin-b and this degradative machinery is the (pro)renin receptor, also known as ATP6AP2, which acts as an accessory subunit and assembly chaperone of the vacuolar ATPase inhibited here by bafilomycin A1 and is required for lysosomal function and autophagy^42^. Turnover rate would then be more informative than abundance, and would explain why the protein has been difficult to quantify in relation to its transcript. In control cells, nutrient restriction alone raised the Renin-b signal. This matches the induction of the endogenous intron-1 promoter by glucose withdrawal described previously ^18,24^ and indicates that the antibody detects the endogenous isoform responding to its physiological stimulus.

The metabolic and mitochondrial changes we observed show remarkable similarity to the endpoints achieved by ischemic preconditioning (IPC), where brief ischemic episodes protect cardiomyocytes against subsequent prolonged ischemia-reperfusion injury. Classical IPC achieves cardioprotection primarily by increasing the threshold for the mitochondrial permeability transition pore (mPTP) opening during reperfusion, thereby limiting cell death^43,44^. This protection is achieved through adenosine A1 receptor activation which triggers downstream cascades involving PKCε translocation to mitochondrial membranes and RISK pathway (PI3K-Akt/ERK) activation^8,35,45–47^. Controlled ROS bursts during the trigger phase function as both signal mediators and pore modulators, with initial transient mPTP opening being essential for establishing the protective phenotype^44,48,49^. The overall phenotype of classical IPC comprises of controlled ROS signalling, preserved mitochondrial membrane potential, and enhanced stress tolerance. The metabolic and mitochondrial profile of Renin-b expressing cells shares key endpoint signatures with ischemic preconditioning, including redox-dependent signalling and enhanced mitochondrial quality control. The stress-inducible nature of the mitophagic response fits this comparison particularly well, since preconditioning is likewise defined by a capacity that manifests only once the challenge occurs. The overlap lies in the resulting phenotype rather than in the triggering mechanism, since Renin-b expression here is constitutive instead of transient. These shared features allow two interpretations. Renin-b may represent a parallel cardioprotective pathway that reaches an IPC-like phenotype through its own molecular route. Alternatively, it may be an endogenous component of the classical IPC machinery that keeps cells in a constitutively preconditioned state.

Collectively, these findings reveal a coherent picture of cellular preconditioning that extends beyond the classical ischemic paradigm. The convergence of metabolic reprogramming, mitochondrial optimization, and stress-response pathway activation observed in both IPC and Renin-b systems suggests common underlying principles of cardioprotective adaptation. Whether achieved through brief ischemic episodes or sustained cytosolic renin expression, the endpoint appears to be a metabolically flexible, stress-resilient cellular phenotype primed for survival under adverse conditions.

## References

1. Clausmeyer, S., Stürzebecher, R. & Peters, J. An alternative transcript of the rat renin gene can result in a truncated prorenin that is transported into adrenal mitochondria. Circulation research 84, (1999).

2. Peters, J. et al. Presence of renin within intramitochondrial dense bodies of the rat adrenal cortex. American Journal of Physiology-Endocrinology and Metabolism 271, E439–E450 (1996).

3. Salari, N. et al. The global prevalence of myocardial infarction: a systematic review and meta-analysis. BMC Cardiovasc Disord 23, 1–12 (2023).

4. Khan, M. A. et al. Global Epidemiology of Ischemic Heart Disease: Results from the Global Burden of Disease Study. Cureus 12, e9349.

5. Evolving Therapies for Myocardial Ischemia/Reperfusion Injury. Journal of the American College of Cardiology 65, 1454–1471 (2015).

6. Reimer, K. A., Vander Heide, R. S. & Richard, V. J. Reperfusion in acute myocardial infarction: effect of timing and modulating factors in experimental models. Am J Cardiol 72, 13G–21G (1993).

7. Simonis, G., Strasser, R. H. & Ebner, B. Reperfusion injury in acute myocardial infarction. Crit Care 16, 1–42 (2012).

8. Hausenloy, D. J. & Yellon, D. M. Reperfusion injury salvage kinase signalling: taking a RISK for cardioprotection. Heart Fail Rev 12, 217–234 (2007).

9. Murphy, E. & Steenbergen, C. Mechanisms underlying acute protection from cardiac ischemia-reperfusion injury. Physiological reviews 88, (2008).

10. Ruiz-Ortega, M. et al. Angiotensin II: a key factor in the inflammatory and fibrotic response in kidney diseases. Nephrology Dialysis Transplantation 21, 16–20 (2006).

11. Tian, Y. et al. Angiotensin II–Induced Ferroptosis in Epithelial Cells Contributes to Kidney Injury via SP1-DPEP1–Mediated SLC3A2 Degradation. Diabetes 75, 548–562 (2026).

12. Dimmeler, S., Rippmann, V., Weiland, U., Haendeler, J. & Zeiher, A. M. Angiotensin II Induces Apoptosis of Human Endothelial Cells: Protective Effect of Nitric Oxide. Circulation Research 81, 970–976 (1997).

13. Wanka, H. et al. Non-secretory renin reduces oxidative stress and increases cardiomyoblast survival during glucose and oxygen deprivation. Sci Rep 10, 1–14 (2020).

14. Wanka, H. et al. Overexpression of Transcripts Coding for Renin-b but Not for Renin-a Reduce Oxidative Stress and Increase Cardiomyoblast Survival under Starvation Conditions. Cells 10, 1204 (2021).

15. Golchert, J. et al. Overexpression of Renin-B Induces Warburg-like Effects That Are Associated with Increased AKT/mTOR Signaling. Cells 11, 1459 (2022).

16. Peters, J., Wanka, H., Peters, B. & Hoffmann, S. A renin transcript lacking exon 1 encodes for a non-secretory intracellular renin that increases aldosterone production in transgenic rats. Journal of Cellular and Molecular Medicine 12, 1229 (2008).

17. Lee-Kirsch, M., Gaudet, F., Cardoso, M. & Lindpaintner, K. Distinct renin isoforms generated by tissue-specific transcription initiation and alternative splicing. Circulation research 84, (1999).

18. Clausmeyer, S., Reinecke, A., Farrenkopf, R., Unger, T. & Peters, J. Tissue-Specific Expression of a Rat Renin Transcript Lacking the Coding Sequence for the Prefragment and Its Stimulation by Myocardial Infarction. Endocrinology 141, 2963–2970 (2000).

19. Sinn, P. L. & Sigmund, C. D. Identification of three human renin mRNA isoforms from alternative tissue-specific transcriptional initiation. Physiological genomics 3, (2000).

20. Shinohara, K. et al. Selective Deletion of the Brain-Specific Isoform of Renin Causes Neurogenic Hypertension. Hypertension 68, 1385–1392 (2016).

21. Wanka, H. et al. Cytosolic renin is targeted to mitochondria and inducesapoptosis in H9c2 rat cardiomyoblasts. Journal of Cellular and Molecular Medicine 13, 2926–2937 (2009).

22. Wanka, H. et al. An alternative renin isoform is cardioprotective by modulating mitochondrial metabolism. J Cell Mol Med 22, 5991–6001 (2018).

23. Wanka, H. et al. Anti-necrotic and cardioprotective effects of a cytosolic renin isoform under ischemia-related conditions. J Mol Med 94, 61–69 (2016).

24. Lutze, P. et al. An Alternative Promoter in Intron1 of the Renin Gene is Regulated by Glucose Starvation via Serum Response Factor. Cell Physiol Biochem 42, 1447–1457 (2017).

25. Isaacs, J. S. et al. HIF overexpression correlates with biallelic loss of fumarate hydratase in renal cancer: novel role of fumarate in regulation of HIF stability. Cancer Cell 8, 143– 153 (2005).

26. Selak, M. A. et al. Succinate links TCA cycle dysfunction to oncogenesis by inhibiting HIF-alpha prolyl hydroxylase. Cancer Cell 7, 77–85 (2005).

27. Kim, J., Tchernyshyov, I., Semenza, G. L. & Dang, C. V. HIF-1-mediated expression of pyruvate dehydrogenase kinase: a metabolic switch required for cellular adaptation to hypoxia. Cell Metab 3, 177–185 (2006).

28. Hwang, H. J. et al. Hypoxia Inducible Factors Modulate Mitochondrial Oxygen Consumption and Transcriptional Regulation of Nuclear-Encoded Electron Transport Chain Genes. Biochemistry 54, 3739–3748 (2015).

29. Dinkova-Kostova, A. T. & Abramov, A. Y. The emerging role of Nrf2 in mitochondrial function. Free Radic Biol Med 88, 179–188 (2015).

30. Chen, Q. M. Nrf2 for protection against oxidant generation and mitochondrial damage in cardiac injury. Free Radic Biol Med 179, 133–143 (2022).

31. Lazarou, M. et al. The ubiquitin kinase PINK1 recruits autophagy receptors to induce mitophagy. Nature 524, 309–314 (2015).

32. Bellot, G. et al. Hypoxia-Induced Autophagy Is Mediated through Hypoxia-Inducible Factor Induction of BNIP3 and BNIP3L via Their BH3 Domains. Molecular and Cellular Biology 29, 2570–2581 (2009).

33. D’Arcy, M. S. Mitophagy in health and disease. Molecular mechanisms, regulatory pathways, and therapeutic implications. Apoptosis 29, 1415–1428 (2024).

34. Jain, A. et al. p62/SQSTM1 Is a Target Gene for Transcription Factor NRF2 and Creates a Positive Feedback Loop by Inducing Antioxidant Response Element-driven Gene Transcription. Journal of Biological Chemistry 285, 22576–22591 (2010).

35. Li, Y. et al. BNIP3L/NIX-mediated mitophagy: molecular mechanisms and implications for human disease. Cell Death Dis 13, 14 (2021).

36. Sena, L. A. & Chandel, N. S. Physiological Roles of Mitochondrial Reactive Oxygen Species. Molecular Cell 48, 158–167 (2012).

37. Scherz-Shouval, R. & Elazar, Z. Regulation of autophagy by ROS: physiology and pathology. Trends in Biochemical Sciences 36, 30–38 (2011).

38. Yun, J. & Finkel, T. Mitohormesis. Cell Metab 19, 757–766 (2014).

39. Madhu, V. et al. The mitophagy receptor BNIP3 is critical for the regulation of metabolic homeostasis and mitochondrial function in the nucleus pulposus cells of the intervertebral disc. Autophagy 19, 1821–1843 (2023).

40. Riis, S., Murray, J. B. & O’Connor, R. IGF-1 Signalling Regulates Mitochondria Dynamics and Turnover through a Conserved GSK-3β-Nrf2-BNIP3 Pathway. Cells 9, 147 (2020).

41. Marchetti, P., Fovez, Q., Germain, N., Khamari, R. & Kluza, J. Mitochondrial spare respiratory capacity: Mechanisms, regulation, and significance in non-transformed and cancer cells. The FASEB Journal 34, 13106–13124 (2020).

42. Peters, J. The (pro)renin receptor and its interaction partners. Pflugers Arch -Eur J Physiol 469, 1245–1256 (2017).

43. Andrienko, T., Pasdois, P., Rossbach, A. & Halestrap, A. P. Real-Time Fluorescence Measurements of ROS and [Ca2+] in Ischemic / Reperfused Rat Hearts: Detectable Increases Occur only after Mitochondrial Pore Opening and Are Attenuated by Ischemic Preconditioning. PLOS ONE 11, e0167300 (2016).

44. Halestrap, A. P., Clarke, S. J. & Javadov, S. A. Mitochondrial permeability transition pore opening during myocardial reperfusion--a target for cardioprotection. Cardiovasc Res 61, 372–385 (2004).

45. Inagaki, K., Churchill, E. & Mochly-Rosen, D. Epsilon protein kinase C as a potential therapeutic target for the ischemic heart. Cardiovasc Res 70, 222–230 (2006).

46. Lasley, R. D. Adenosine Receptor-Mediated Cardioprotection-Current Limitations and Future Directions. Front Pharmacol 9, 310 (2018).

47. Heusch, G. Molecular basis of cardioprotection: signal transduction in ischemic pre-, post-, and remote conditioning. Circulation Research 116, 674–699 (2015).

48. Hausenloy, D. J., Mocanu, M. M. & Yellon, D. M. Cross-talk between the survival kinases during early reperfusion: its contribution to ischemic preconditioning. Cardiovasc Res 63, 305–312 (2004).

49. Miura, T., Tanno, M. & Sato, T. Mitochondrial kinase signalling pathways in myocardial protection from ischaemia/reperfusion-induced necrosis. Cardiovasc Res 88, 7–15 (2010).

